# A Strategy to Assess Variation in HLA Genes and Pharmacogenes in Autism

**DOI:** 10.64898/2026.11.27.769677

**Authors:** Tychele N. Turner

## Abstract

Autism is a highly heritable neurodevelopmental disorder affecting approximately 1 in 31 individuals. Both common and rare genetic variants contribute to autism risk. While most prior studies have relied on chromosome microarray and whole-exome sequencing, recent advances in whole-genome sequencing (WGS) now allow investigation of genomic regions that were previously difficult to assess, including rare noncoding variants and complex loci. This technical proof-of-concept study examines genes in two such regions: human leukocyte antigen (HLA) genes (*HLA-A, HLA-B, HLA-C, HLA-DQA1, HLA-DQB1, HLA-DRB1*) and pharmacogenes (*CYP2C9, CYP2B6, CYP2C19, CYP2D6, CYP3A5, NUDT15*). Previous autism studies investigated these regions using targeted genotyping and microarray approaches, but comprehensive evaluation with WGS remains limited. Some studies have reported nominal enrichment of specific HLA alleles in autism, whereas pharmacogenes are primarily clinically relevant because they influence drug metabolism and medication response rather than autism risk itself. Using short-read WGS data from 40 autism quad families (father, mother, proband, unaffected sibling), I developed a family-based analytic framework to profile HLA variation with Kourami and pharmacogene variation with Aldy. Although the sample size is modest, this technical proof-of-concept study demonstrates that these challenging genomic regions can be analyzed using WGS, for the majority of individuals, and provides a foundation for future large-scale investigations in family-based autism cohorts with WGS data.

## BACKGROUND

Autism is a neurodevelopmental disorder that affects approximately one in 31 individuals (1). Twin and family studies estimate its heritability at approximately 80% (2-4), underscoring a strong genetic basis. Over the past decade, large-scale chromosome microarray-based and next-generation sequencing-based studies have uncovered numerous rare and common variants contributing to autism risk (5-19). The majority of samples analyzed by sequencing, in studies of autism, have been evaluated using whole-exome sequencing (WES), which focuses on the most biologically relevant regions of the genome (i.e., protein-coding genes). However, WES does not comprehensively characterize all genomic regions. In particular, much of the noncoding genome and many complex genomic regions are either insufficiently covered or not assessed at all. Over the last several years, there has been a transition towards whole-genome sequencing (WGS) in autism. This has yielded new discoveries in the noncoding regions of the genome (20-26) and enables a new opportunity to look at complex genomic regions in thousands of families with autism. Genes that are in complex regions of the genome, and are a focus of this technical proof-of-concept study, include those at the human leukocyte antigen (HLA) locus (27) and pharmacogenes (28).

The HLA locus is one of the most polymorphic and structurally complex regions in the genome, encoding essential receptors that regulate immune function (27). Due to its complexity, HLA variation has been excluded or understudied in autism WGS studies. However, previous studies using chromosome microarrays or targeted HLA assessment have reported nominal associations with specific HLA alleles (29-41). The sample sizes in these studies have been relatively small (from ∼20 individuals (29) to ∼1,500 individuals with autism (40)) with limited replication of signals. While there is a rationale for exploring this area, the small sample size of previous studies leaves the field without definitive evidence. A broader characterization of HLA diversity across large autism cohorts, for example the thousands of families with WGS in SPARK (42), SSC (43), and MSSNG (44) would help evaluate whether specific haplotypes do or do not contribute to autism risk and heterogeneity.

Pharmacogenes (45) are polymorphic and structurally complex, which has limited their systematic analysis in autism (46). Variation in these genes can be used to classify individuals into metabolizer categories defined by the Clinical Pharmacogenetics Implementation Consortium (CPIC) (47). These categories are associated with differences in drug metabolism (e.g., Poor, Ultrarapid) and may contribute to variability in treatment response. Although pharmacogenomic alleles are not generally considered contributors to autism risk, they may still be relevant in the context of medication response. Children with autism are sometimes prescribed medications, such as risperidone and aripiprazole (48). Incorporating pharmacogene profiles into autism WGS studies may help support exploratory genotype-phenotype analyses aimed at assessing whether pharmacogene variation is associated with differences in treatment-related outcomes and could help inform future studies.

In this technical proof-of-concept study, I utilized a family-based framework and the tools Kourami (49) and Aldy (50, 51) to examine HLA and pharmacogene variation, respectively, in 40 families with autism. This study focuses on the ability to examine these complex genes, in the majority of individuals, from short-read sequencing data. These analyses demonstrate the feasibility of applying these tools within a family-based framework and support their potential use in future larger-scale WGS studies of autism. An important note is that I did not perform any association testing, medication-response analyses, or clinical outcome analyses in this study.

## METHODS

### Study Cohort

I analyzed a cohort of 40 quad families, each comprising a father, mother, proband, and unaffected sibling, from the Simons Simplex Collection (20). This resulted in a total of 160 individuals (**Supplementary Table S1**) with ∼30x short-read WGS data.

### HLA Assessment

Alignment files (i.e., CRAMs) were processed with the HLA-typing tool Kourami (49). Kourami implements a graph-based assembly and genotyping strategy designed to improve allele resolution in regions where conventional linear-reference alignment can be ambiguous. Briefly, Kourami constructs and traverses an HLA sequence graph derived from reference panels and then evaluates candidate allele combinations supported by the sequencing reads from the sample. Predicted alleles are subsequently compared against population and database references to support standardized allele calling and reporting. I ran Kourami v0.9.6 as follows: 1) obtained the GRCh38-compatible Kourami reference bundle using the Kourami download_grch38.sh script, 2) prepared the whole-genome reference FASTA (hs38NoAltDH.fa) for read processing by generating the required BWA (52) index using the bwa index command, 3) generated the IMGT-formatted panel expected by Kourami using the formatIMGT.sh script. For each sample, I extracted reads relevant to the HLA locus using the alignAndExtract_hs38DH.sh script and supplied these HLA-enriched reads to the main Kourami workflow. Kourami was then run using the Kourami.jar script. Kourami performed allele inference by leveraging the read evidence to identify the most likely alleles at each locus, accounting for the diploid nature of the genome. This approach helps mitigate miscalls that can arise from the combination of high sequence similarity between HLA paralogs, extensive allelic diversity, and mapping bias. Allele calls were produced in a standardized HLA nomenclature suitable for downstream summarization and comparison across samples. In this analysis, Kourami was used to type the following HLA genes: *HLA-A, HLA-B, HLA-C* (class I loci) and *HLA-DQA1, HLA-DQB1*, and *HLA-DRB1* (class II loci). Output files from Kourami were collected for each sample and used as the final HLA genotype results for subsequent analyses.

### Pharmacogene Assessment

Alignment files in CRAM format were analyzed with Aldy (50, 51), a widely used pharmacogenomics genotyping framework developed to accurately characterize complex genetic variation in pharmacogenes. Aldy is designed for genes that are challenging to genotype from short-read sequencing data due to factors such as high sequence homology with pseudogenes or paralogs, repetitive regions, and frequent star-allele defining haplotypes. In contrast to variant-by-variant approaches, Aldy performs haplotype-aware inference to reconstruct diplotypes while explicitly modeling gene copy number and structural configurations when necessary. My analysis targeted six pharmacogenes (*CYP2C9, CYP2B6, CYP2C19, CYP2D6, CYP3A5*, and *NUDT15*) because these loci are 1) actionable, 2) commonly included in pharmacogenomics guidelines, and 3) supported by Aldy with high-confidence genotyping performance in typical next-generation sequencing datasets (50, 51). For each sample, CRAM-based alignments were supplied to Aldy version 4.8.2 using the GRCh38 genome build configuration. Specifically, aldy genotype was run with the -p set to wgs and the -g set to the gene of interest. Through this process, Aldy evaluated read evidence across each targeted locus and assigned CPIC metabolizer categories when possible, using its internal database.

## RESULTS

### HLA Genotyping

HLA genotypes were successfully assessed for all 160 individuals in this study (**Figure 1**). Since HLA calling is particularly sensitive to allele ambiguity and phasing uncertainty, I performed a quality assessment based on Mendelian transmission in parent-child trios (**Supplementary Table S2, Supplementary Table S3**). Transmission was considered consistent when the genotype of each child at a given locus could be explained by inheritance of one allele from each parent without additional assumptions. At the HLA allele-group level (e.g., A*03), Mendelian consistency was perfect, for all genes, in all children (100%), indicating highly reliable low-resolution assignments and supporting analyses that rely on group-level calls. At higher resolution using full allele designations (e.g., A*03:01:01G), Mendelian consistency (across all six genes within the individual) declined to 70 children (87.5%). However, this was due to Mendelian inconsistency in one gene on average in each of these individuals. Therefore, the Mendelian consistency, overall, in the entire dataset is 97.7% (**Supplementary Table S3**). The small reduction in Mendelian consistency, when using full allele designations, likely reflects the inherent difficulty of distinguishing closely related alleles and reconstructing phased haplotypes from short-read WGS data, rather than a generalized failure of HLA inference, given the preserved accuracy at the group level. Accordingly, high-resolution analyses may be most appropriate either within the Mendelian-consistent subset or long-read sequencing could be pursued for the 2.3% of the data where there is inconsistency at the full allele designation. There was substantial HLA diversity across loci, including 14 *HLA-A*, 22 *HLA-B*, 13 *HLA-C*, six *HLA-DQA1*, five *HLA-DQB1*, and 12 *HLA-DRB1* allele groups (**Figure 1**). These data also support reconstruction of individual-level HLA haplotypes at the allele group and when possible, at the full allele designation (**Figure 2**).

**Figure 1:**
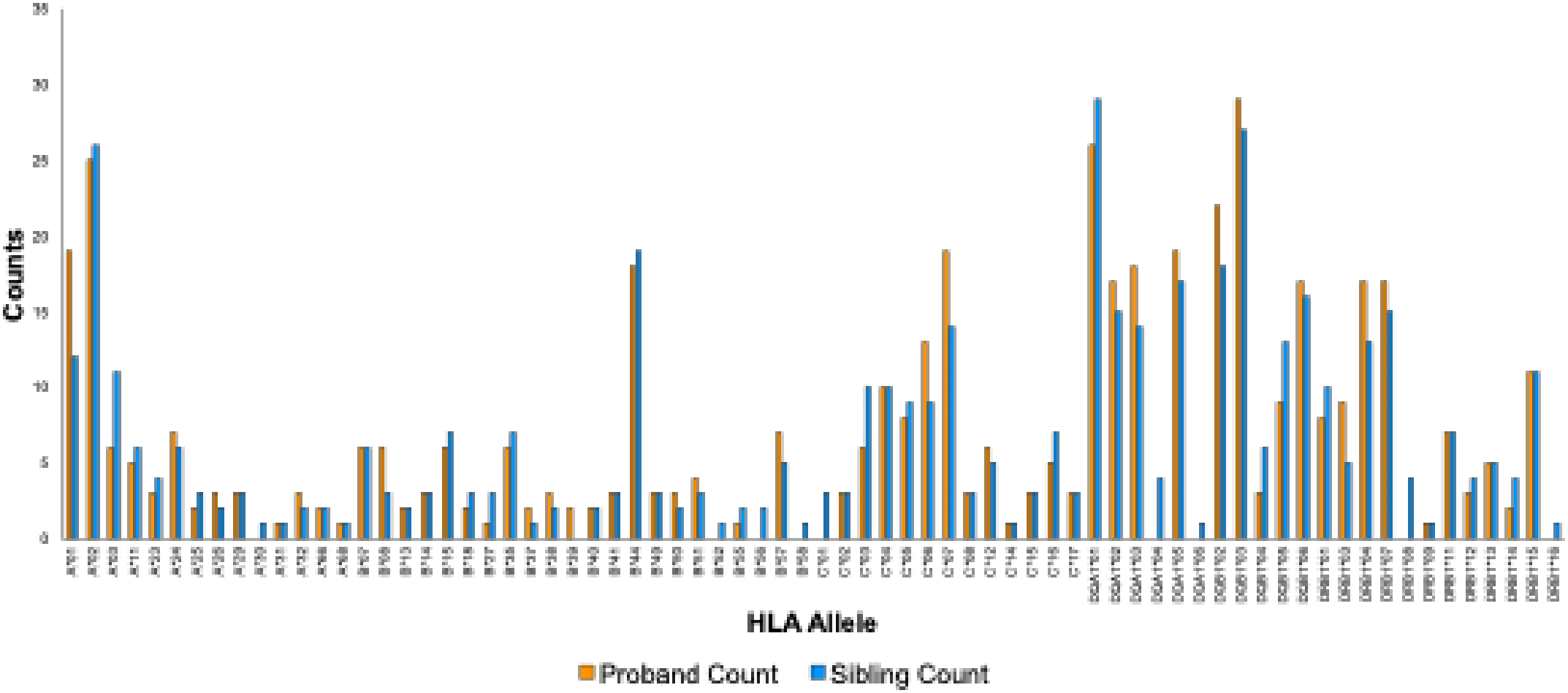
HLA allele groups identified for the 80 children in this study. Orange = proband. Blue = unaffected sibling.

**Figure 2:**
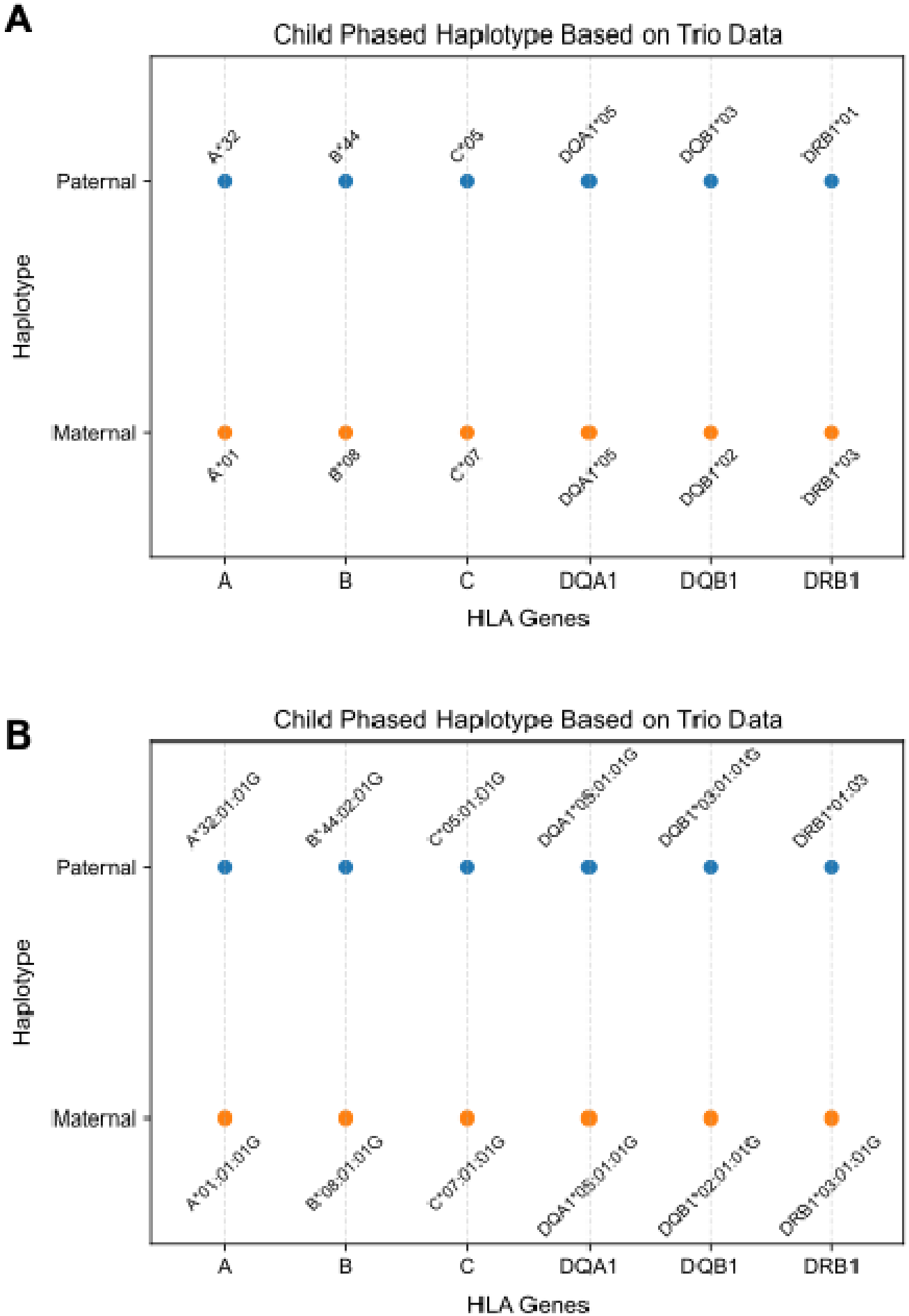
Phase HLA Haplotypes in One Individual. A) Phased haplotype based on allele group. B) Phased haplotype based on full allele designations for the same individual as shown in A).

### Pharmacogene Genotyping

Genotypes were attempted for all six pharmacogenes evaluated in this study (**Supplementary Table S4**). Trio-based Mendelian transmission (**Supplementary Table S5**) was again used as a QC metric, revealing gene-specific differences in concordance. *CYP2C19, CYP2C9, CYP3A5*, and *NUDT15* showed perfect Mendelian consistency (100%), supporting high confidence in downstream CPIC inference. *CYP2B6* showed only a modest reduction in Mendelian consistency (97.4%), which demonstrates an overall strong genotype quality with limited locus-dependent variability. The primary outlier was *CYP2D6*, which exhibited substantially lower Mendelian consistency even when considering more complex allele annotations (81.9%). This pattern is consistent with the well-established technical complexity of *CYP2D6* genotyping (53), including frequent structural variation, complex star-allele architectures, and high sequence homology with nearby pseudogenes that can confound short-read methods. In this context, the trio design provides a valuable safeguard by enabling analyses to be restricted to individuals with Mendelian-consistent *CYP2D6* calls, thereby reducing the risk of genotype-to-CPIC misclassification. Finally, pharmacogene genotypes were translated into CPIC metabolizer categories (Indeterminate, Intermediate, Normal, Poor, Rapid, or Ultrarapid), and predicted CPIC distributions were summarized for each gene (**Figure 3A, Supplementary Table S6, Supplementary Table S7**). Several genes showed substantial CPIC diversity within the cohort (notably *CYP2B6* and *CYP2C19*), whereas others were represented by fewer phenotype categories (e.g., *CYP3A5*). These patterns align with known differences in allele frequencies and functional variation across pharmacogenes and provide a foundation for interpreting CPIC-guided actionability in this dataset. As with HLA, these analyses also enable reconstruction of pharmacogene haplotypes for each individual (**Figure 3B**).

**Figure 3:**
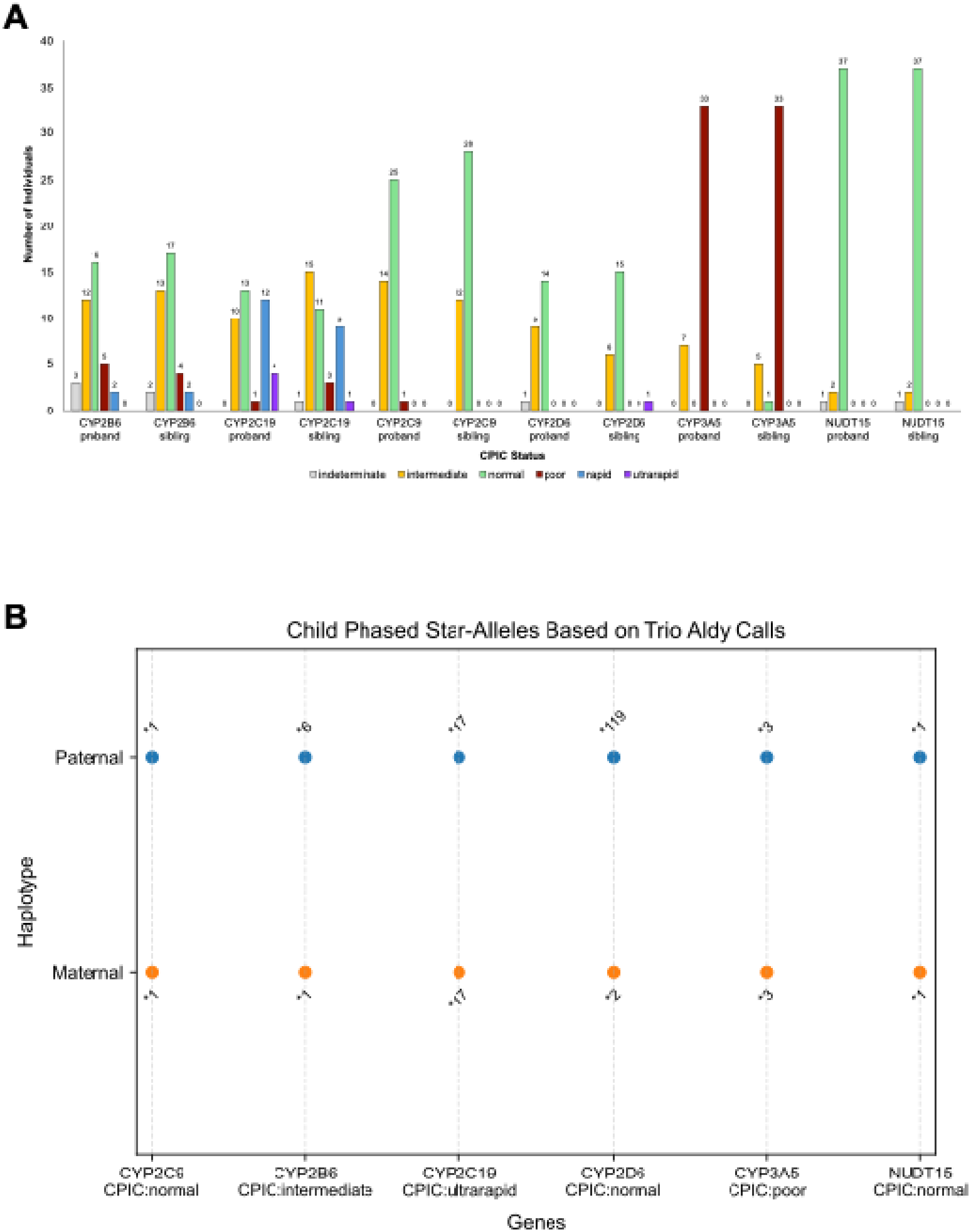
Pharmacogene results. A) Shown is the CPIC status (determined by Aldy) for every gene in the children assessed in this study. Please note that individuals that did not have Mendelian consistent genotypes are not shown. B) Shown is the phased haplotype of pharmacogenes in one individual. The star allele and CPIC category are both present in this plot.

## DISCUSSION

The increased use of WGS in families with autism enables study of regions of the genome that were not fully ascertainable with previous sequencing technologies. In this proof-of-concept technical study, I focused on two gene sets that are difficult to assess (i.e., HLA and key pharmacogenes). By utilizing a family-based framework and the tools Kourami and Aldy, most individuals (and genes) can be successfully assessed from WGS. This is an important practical result on its own: it lowers a long-standing technical barrier and makes it feasible to bring HLA gene and pharmacogene information into the same analytic framework that is now routinely used for autism genomics studies.

A central point of the work is that family-based designs improve genotype quality and interpretability in complex loci. Both HLA and pharmacogene alleles are constrained by Mendelian inheritance, so trios provide a validity check that is not available in unrelated samples. In this study, 100% of HLA group level findings were Mendelian consistent and 97.7% of HLA full allele designations were consistent. For the pharmacogenes, four of the genes exhibited 100% Mendelian consistency, one exhibited 97.4% Mendelian consistency, and one gene was more difficult to assess with 81.9% Mendelian consistency (*CYP2D6*). This is important because most genes are assessable in the data and the trio-based framework can flag problematic calls, sample swaps, or loci that require additional scrutiny. Researchers can then decide if they want to proceed with only the data meeting Mendelian consistency or use another method (e.g., long-read sequencing) to assess the small fraction of the data that does not meet Mendelian consistency.

The HLA locus is a highly variable and structurally complex region of the genome, and it encodes receptors central to immune regulation. Some HLA alleles have been implicated with nominal association in autism but not in large sample sizes. In parallel, pharmacogenes capture information relevant to response to medication. Overall, these variants are not expected to explain autism risk but may help account for differences in how individuals respond to medications. In this study, I did not perform any association testing, medication-response analysis, or clinical outcome analysis as the sample size is small. Rather this is a proof-of-concept showing the ability to assess these HLA genes and pharmacogenes from short-read WGS.

Several limitations remain. The current sample size is intended for feasibility and pipeline demonstration rather than association testing, and larger cohorts will be required to assess population-level patterns and links to phenotypes. Future work should consider ancestry-stratified analyses. Furthermore, in this study, I did not perform orthogonal validation (e.g., long-read sequencing, PCR-based genotyping or a second genotyping tool). This is a limitation of this study and the reported Mendelian consistency rates represent upper bounds on true accuracy, not definitive error rates.

In summary, this study provides a technical proof-of-concept that HLA and pharmacogene alleles can be detected from autism family short-read WGS data using specialized tools, and that trio-based analysis can further improve the quality and interpretability of the calls. These advances open a path to systematically evaluating whether there are *potential* immunogenetic contributions to autism heterogeneity (or not) and to embedding relevant pharmacogene information into autism genomic studies.

## DECLARATIONS

### Ethics approval and consent to participate

The Washington University in St. Louis Institutional Review Board determined this study as “Not Human Subjects Research.” For reference, the WashU IRB number for this study is 202103260. The statement regarding their determination was as follows: “Because you are not receiving identifiable data or specimen and have signed an agreement with the original holder which prohibits re-identification, this activity is not considered to meet federal definitions under the jurisdiction of an IRB and therefore falls outside the purview of the HRPO.” All research was conducted in accordance with the Declaration of Helsinki.

## Acknowledgements

I am grateful to all of the families at the participating Simons Simplex Collection (SSC) sites, as well as the principal investigators (A. Beaudet, R. Bernier, J. Constantino, E. Cook, E. Fombonne, D. Geschwind, R. Goin-Kochel, E. Hanson, D. Grice, A. Klin, D. Ledbetter, C. Lord, C. Martin, D. Martin, R. Maxim, J. Miles, O. Ousley, K. Pelphrey, B. Peterson, J. Piggot, C. Saulnier, M. State, W. Stone, J. Sutcliffe, C. Walsh, Z. Warren, E. Wijsman). I appreciate obtaining access to SSC whole-genome sequencing data on SFARI Base. Approved researchers can obtain the SSC population dataset described in this study by applying at https://base.sfari.org.

